# Linking Moss Growth Habit to Carbon Assimilation Capacity

**DOI:** 10.64898/2026.12.12.773558

**Authors:** Taylor McNamee, Aleca Borsuk

**Affiliations:** Columbia University, New York, NY, USA; New York Botanical Garden, Bronx, NY, USA

**Keywords:** moss, pleurocarpous, acrocarpous, ecophysiology, carbon assimilation, respiration, quantum efficiency

## Abstract

Moss photosynthetic productivity is a critical yet understudied component of Earth’s carbon balance. Although moss gas exchange has been quantified based on cell, leaf, and canopy characteristics, the implications of moss growth habit for photosynthetic productivity are less understood. Mosses can be readily distinguished by growth habit as either acrocarpous (upright) or pleurocarpous (prostrate). In this study, we used micro-computed tomography (microCT) to understand the relationship between growth habit and photosynthetic productivity in acrocarpous vs. pleurocarpous mosses common to the Northeastern US. Our results indicate higher photosynthesis in pleurocarpous mosses compared to acrocarpous mosses, suggesting divergent productivity according to growth habit. We also found a positive correlation between maximum CO_2_ assimilation rate and shoot surface area-to-volume ratio across growth habits. This work provides insight into divergent photosynthetic strategies between the two major growth habits, with implications for improved carbon balance models and efficacy of moss in green infrastructure applications.

## Introduction

Mosses have persisted on Earth for more than 400 million years (Pope, 2016; Lueth & Reski, 2023) as crucial components of the forest understory, providing ecosystem services including shelter to invertebrates (Gerson, 1982), thermal insulation (Wilson, 2024), water retention (Anderson et al., 2010; Wang & Bader, 2018), and nitrogen fixation (DeLuca et al., 2002). Mosses are particularly important drivers of carbon assimilation in the forest understory and can strongly influence forest-floor carbon balance (Martin & Adamson, 2001; Grau-Andrés et al., 2022). Over 20,000 moss species have been described (Pope, 2016), with wide variation in morphology within and across taxa. Moss gametophores, i.e., photosynthetic “shoots”, are primarily characterized by two growth habits: acrocarpous mosses generally grow upright, and pleurocarpous mosses typically grow prostrate (Pope, 2016; La Farge-England, 1996).

Specifically, acrocarpous mosses tend to have a noticeable single costa and erect, rarely branched stems, and grow in cushions (Pope, 2016; Vitt, 1984; La Farge-England, 1996). Pleurocarps, contrastingly, have more complex, highly branched stems (costate or not) and tend to grow in mats (Pope, 2016; Vitt, 1984; La Farge-England, 1996). In early-diverging moss species, there was evidence of the cladocapry growth type in which reproductive structures formed at the apices of unspecialized lateral branches observed broadly across groups, unspecific to any particular lineage (Huttunen et al., 2018; La Farge-England, 1996).

Evidence suggests different growth habits are associated with habitat preference and ecological function, with acrocarpous mosses generally being found on horizontal surfaces such as the forest floor and pleurocarpous mosses growing on vertical surfaces such as tree trunks (Huttunen et al., 2018; La Farge-England, 1996; Hedges & Kumar, 2009). Studies show that acrocarpous mosses are evolutionarily older than pleurocarpous mosses, suggesting that pleurocarpy is an advantageous adaptation (De Luna et al., 1999; Huttunen, 2004; Johnson et al., 2016; La Farge-England, 1996; Newton & De Luna, 1999). These distinct growth habits likely have ecological relevance to species-specific ecosystem services, including carbon assimilation and water retention (Korrensalo et al., 2017; Wang & Bader, 2018; Wang et al., 2014). Yet the structural traits underlying these different growth habits and their implications for photosynthetic productivity have not been well studied. Waite & Sack (2010) classified how physiological traits (e.g., A_max_) of a subset of Hawaiian mosses varied with anatomical traits such as cell and leaf size (length, width, height, area, etc.) and canopy density and height. They found strong form-function linkages across 10 species and a strong negative correlation between light-saturated assimilation rate per mass (A_mass_) and canopy mass per area (Waite & Sack, 2010), indicating that moss canopy can serve as a proxy for photosynthesis, with denser canopies showing decreased net assimilation. The plasticity of pleurocarp branching likely explains their ability to sequester more CO_2_ than acrocarps on average, due to increased open space and a less dense canopy (Carriquí et al., 2019; Niinemets & Tobias, 2019; Waite & Sack, 2010). Yet the role of vegetative surface area by shoot (per unit canopy volume; SAV_shoot_) in CO_2_ assimilation at the species level remains unclear. To further investigate the relationship between SAV_shoot_ and photosynthetic ability, we used micro-computed tomography (microCT) to characterize the 3D canopy architecture of six diverse moss species, complemented by laboratory measurements of variation in moss photosynthetic properties.

We hypothesized that SAV_shoot_ would positively correlate with higher photosynthetic productivity, with growth habit driving this relationship. Specifically, we anticipated pleurocarpous mosses would have greater SAV_shoot_ than acrocarpous mosses and, consequently, higher carbon assimilation due to faster diffusion. This study used six moss species common to the northeastern US, collected within the New York City metro region, to inform potential use in regional urban green infrastructure (Alam, 2022; Anderson et al., 2010; Wooster et al., 2022).

This study also aims to inform local and global carbon balance by enabling more accurate fluxes in forest models based on species presence (Druel et al., 2019; Park et al., 2018; Shi et al., 2021).

## Materials and Methods

### Sample Collection

Mosses were collected from two coastal temperate forests in southern New York (40°51′49″ N, 73°52′42″ W and 40°56’48” N, 72°59’35” W). Six species were collected: three common acrocarpous and three common pleurocarpous. All six species *Bryum argenteum* (BRAR), *Leucobryum albidium* (LEAL), *Syntrichia ruralis* (SYRU), *Callicladium haldanianum* (CAHA), *Haplohymenium triste* (HATR), and *Leptodictyum riparium* (LERI). represent distinct leaf and canopy morphology (Pope, 2016; Table 1). The species were collected from a diverse array of microhabitats, including tree trunks and bases, fallen tree trunks or logs, and rock and concrete surfaces. Specimens were maintained in the Pfizer Plant Research Laboratory at the New York Botanical Garden for subsequent data acquisition and analysis.

**Table 1.** Moss taxa studied for 3D leaf structure and ecological function, arranged by growth habit, species, and habitat conditions. Scale bars are approximate. *Bryum argenteum* (BRAR), *Leucobryum albidium* (LEAL), *Syntrichia ruralis* (SYRU), *Callicladium haldanianum* (CAHA), *Haplohymenium triste* (HATR), and *Leptodictyum riparium* (LERI).

| **Growth Habit** | **Species** | **Habitat Conditions and Range** | ***In-situ*** | **MicroCT** |
|---|---|---|---|---|
| Acrocarpous | BRAR | Sunny, open-canopy area; gravel or sandy soil; thrives with minimal competition. Cosmopolitan.<br>Found globally; native to Hawai'i. | 20 mm | 1000 µm |
|  | LEAL | Partially shaded forest floor; prefers well-moistened soil.<br>Native in eastern North America, while also found in Central and South America | 20 mm | 1000 µm |
|  | SYRU | Sunny, open-canopy area; gravel or sandy soil. Cosmopolitan.<br>Found globally, native to North and South America. | 20 mm | 1000 µm |
| Pleurocarpous | CAHA | Moist, shady areas. Most likely found on decaying wood.<br>Widespread throughout northeastern North America. | 20 mm | 1000 µm |
|  | HATR | Tree bark and longs in moist hardwood forests.<br>Found in northeastern USA and parts of Southern Canada. | 20 mm | 1000 µm |
|  | LERI | Wet hardwood forests; areas subjected to frequent flooding. Almost always found near a water source.<br>Found throughout North America. | 20 mm | 1000 µm |

### Measurements - morphological traits

#### MicroCT imaging and reconstruction

To characterize the 3D structure of each moss species, an established machine learning pipeline for micro-CT imaging and analysis of plant tissues was used to extract photosynthetic surface area per unit volume (SAV) and determine the micro-resolved canopy architecture of each species (Borsuk et al., 2022). To obtain the SAV_shoot_ of each species, we took a single shoot from each of the six species. We enclosed all samples in thermoplastic film (Parafilm) to prevent desiccation, allow X-ray transmission, and minimize movement during scanning. We placed the prepared samples in a custom 6-chamber plastic holder for scanning. We acquired microCT data at CUNY City College of New York using the SkyScan 1172 (Bruker) microCT system. Each species was projected at 5 µm resolution to maximize the field of view. We followed the scanning procedure described by Palacio-Mancheno et al. (2014). The total scan time was approximately 2.5 hours. For reconstruction, a modified back-projection reconstruction and post-alignment compensation algorithm, as described by Palacio-Mancheno et al. (2014), was used to generate and optimize cross-sectional images from the X-ray projections. The calibration scans were then used to transform the grayscale dataset into Hounsfield units (HU) by assigning an HU value of 0 to the average grayscale index of saline and an HU value of –1000 to black pixels (air), isolating the structural details of each shoot.

#### Image segmentation

Using the reconstructed scan of all six samples, the files were imported into Fiji (ImageJ) to generate a 3D model of each species. We isolated each sample from the master stack and cropped it to remove evidence of the plastic holder. First, the images were thresholded to separate the moss sample from the Parafilm covering. Then, the thresholded image stack was smoothed and edited by removing outliers, despeckling, and manually identifying pixels as noise or plant material to obtain a clear projection of the entire shoot. The final image sequence for each shoot was purified in ImageJ to determine the SAV_shoot_ from each species by extracting the SA and V values using BoneJ (Doube et al., 2010), an open-source plugin for Fiji (ImageJ) used to analyze porous materials (Table 2).

**Table 2.** Derived SAV_shoot_ for each study species.

| **Growth Habit** | **Species** | **SAV<sub>shoot</sub> (cm<sup>-1</sup>)** |
|---|---|---|
| Acrocarpous | BRAR | 798.96 |
|  | LEAL | 682.74 |
|  | SYRU | 333.25 |
| Pleurocarpous | CAHA | 308.17 |
|  | HATR | 473.15 |
|  | LERI | 1005.67 |

### Measurements - photosynthetic traits

Samples of each species for CO_2_ flux measurements were collected in March 2026. Fluxes were collected using a LI-COR LI-6800 portable photosynthesis system with the 6800-18 Aquatic Chamber and port adapter for mounted specimens.. were captured at Photosynthetic Photon Flux Densities (PPFD) of 0, 50, 150, 300, 600, 900, 1200, 1500, and 1800 μmol m^-2^ s^-1^ with steady-state parameters of 500 μmol s^-1^ air flux, 50% relative humidity, and 33°C ambient temperature. Three light response curve measurements were obtained for each species.

The fluxes reported by the LI-6800 were divided by the dry mass of each sample (g) to obtain a normalized assimilation rate for each species, and the results were then averaged across three replicates. The normalized fluxes were fitted to a non-rectangular hyperbola using the nls function from the R package stats (R version 4.6.0; R Core Team, 2026). Each model generated species-specific light response curves (LRCs) by plotting fitted CO_2_ assimilation rate per unit mass (A_n_) vs. PPFD using the ggplot function from the R package tidyverse (Wickham et al., 2019; Fig. 1). Light-response parameters were determined from each LRC: the maximum assimilation rate by mass (A_max_) was determined as the maximum A_n_ at a discrete PPFD value between 0 and 1800; the dark respiration rate per mass (R_D_) was determined as the negative A at zero PPFD; the light compensation point (I_comp_) as the x-intercept; the quantum efficiency (QE) as the initial slope; and the saturation irradiance (I_sat_) as the irradiance at which 95% of the light-saturated A was achieved (Waite & Sack, 2010; Table 1 and Suppl. Table 1).

**Figure 1.**
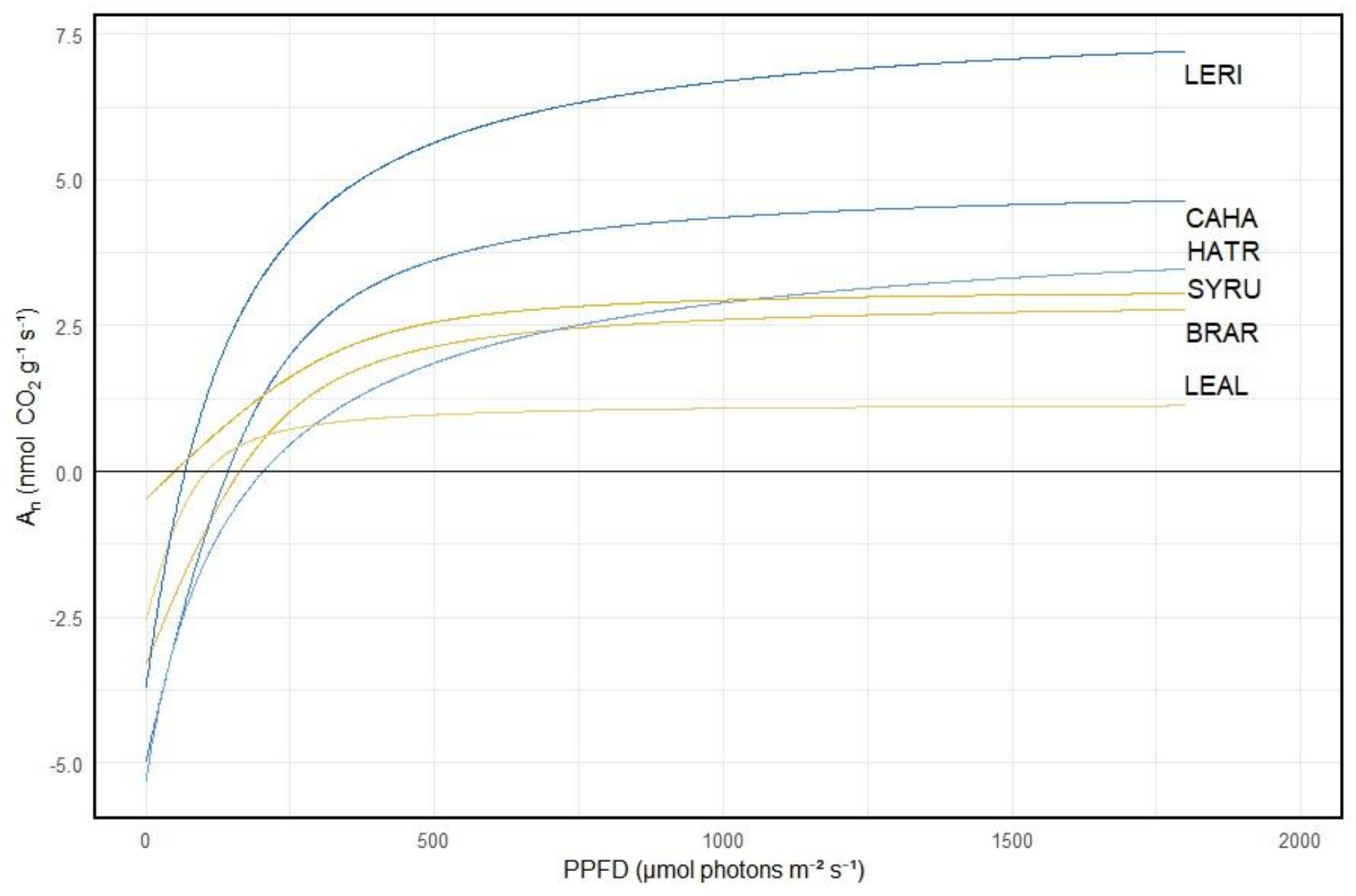
Light response curves for six moss species. A non-rectangular hyperbola (NRH) was fitted for each species using nonlinear least-squares regression (NLS). Legend: yellow, acrocarpous; blue, pleurocarpous; LERI, *Leptodictyum riparium*; CAHA, *Callicladium haldanianum*; HATR, *Haplohymenium triste*; AUAN, *Aulacomnium androgynum*; BRAR, *Bryum argenteum*; LEAL, *Leucobryum albidium*.

### Statistical analysis

Statistical analyses of traits were performed in base R version 4.6.0 (R Core Team, 2026). A_max_, R_D_, and QE were compared across groups using dot plots, with error bars representing standard deviation. Differences were calculated using a one-way t-test, grouped by growth type for each desired functional trait. Effect size was calculated using Hedges’ g with the R package effsize (Torchiano, 2020).

SAV_shoot_ between the two groups was compared using a one-way t-test for significance and a Hedges’ g-test for effect size. Hedges’ g measured the magnitude of the difference between groups, independent of sample size, to reduce bias. Within each growth type, a linear regression model examined the relationship between Amax and SAV, using R^2^ as a measure of fit.

## Results

### Morphological traits

Mean SAV_shoot_ did not differ significantly between acrocarpous and pleurocarpous moss shoots (t-test, p > 0.05; Hedges’ g = 0.024); acrocarpous mosses had a mean SAV_shoot_ of 604.98 cm^-1^, and pleurocarpous mosses had 595.66 cm^-1^. LERI (pleurocarpous) had the highest SAV_shoot_ (1005.67 cm^-1^; Table 1), and CAHA (pleurocarpous) had the lowest (308.17 cm^-1^; Table 1). SAV_shoot_ differed more between pleurocarpous mosses (range = 697.50 cm^-1^) than between acrocarpous mosses (range = 465.71 cm^-1^).

### Photosynthetic traits

Across all species, A_max_ varied by 6.08 nmol CO_2_ g^-1^ s^-1^ (Suppl. Table 1). LERI, a pleurocarpous species, had the highest A_max_ (7.21 nmol CO_2_ g^-1^ s^-1^; Fig. 1, Suppl. Table 1), while LEAL, an acrocarpous species, had the lowest A_max_ (1.13 nmol CO_2_ g^-1^ s^-1^; Fig. 1, Suppl. Table 1). All species of pleurocarpous mosses had higher A_max_ rates compared to the acrocarpous mosses (Fig. 1). The difference in A_max_ was statistically insignificant, though when corrected for sample size bias, pleurocarps had substantially higher A_max_ than acrocarps (t-test, p > 0.05; Hedges’ g = -1.45; Fig. 2). Similarly, pleurocarpous mosses had insignificantly though substantially higher R_D_ than acrocarpous mosses (t-test, p > 0.05, Hedges’ g = -1.70; Fig. 2). The difference in quantum efficiency (QE) between the two groups was significant and substantial (t-test, p < 0.05, Hedges’ g = -1.97; Fig. 2). I_comp_ (t-test, p > 0.05; Hedges’ g = -0.43; Suppl. Fig. 1) and I_sat_ (t-test, p > 0.05; Hedges’ g = -0.45; Suppl. Fig. 1) were both insignificant and unsubstantial between acrocarps and pleurocarps (Suppl. Table 1)

**Figure 2.**
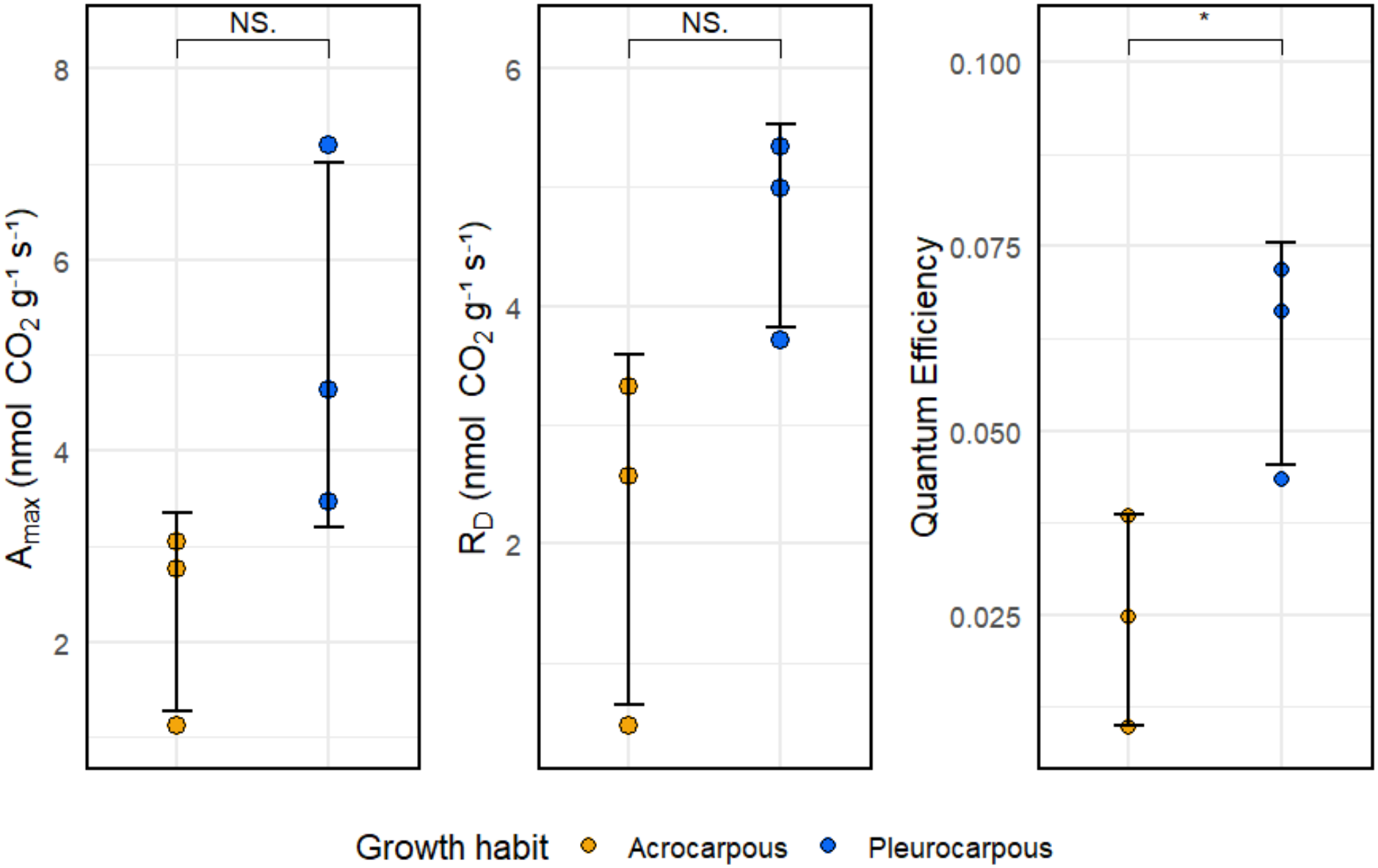
Comparison of A_max_, R_D_, and quantum efficiency by growth habit. Error bars represent one standard deviation from the mean of each growth type for each trait (NS. = not significant; * = p ≤ 0.05 and > 0.01).

The relationship between SAV_shoot_ and A_max_ was modeled by linear regression for pleurocarps (R^2^ = 0.858, degrees of freedom (df) = 1, slope = 0.0045) and acrocarps (R^2^ = 0.994, df = 1, slope = 0.0043). Acrocarpous mosses had lower A_max_ values overall (Fig. 3). The linear relationship for all six species, ungrouped by growth habit, was reduced in fit (R^2^ = 0.582, df = 4, slope = 0.0043) compared to the linear relationships grouped by growth habit.

**Figure 3.**
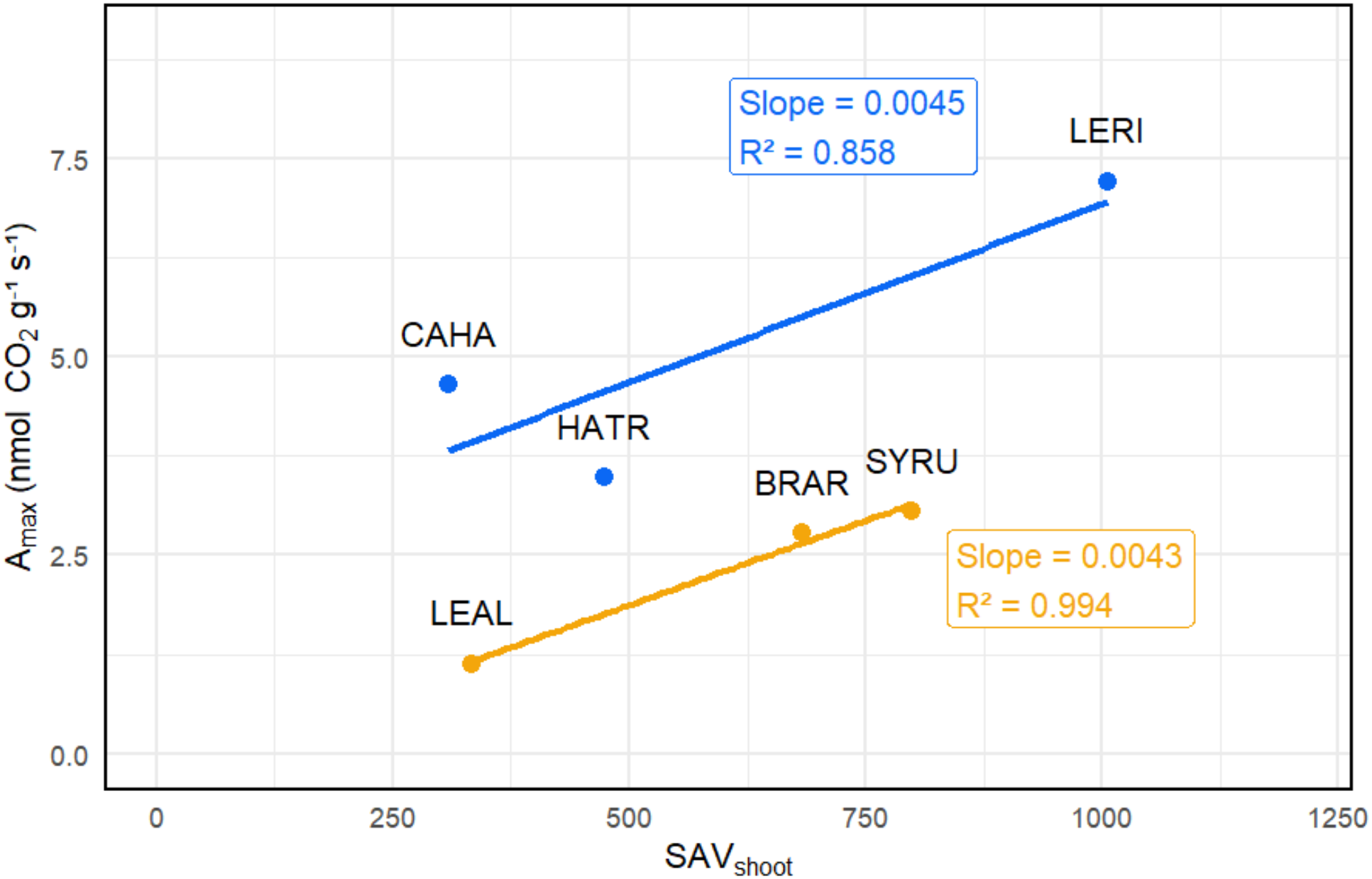
Relationships between SAV_shoot_ and A_max_ by growth habit (acrocarpous vs. pleurocarpous). Legend: yellow, acrocarpous; blue, pleurocarpous; LERI, *Leptodictyum riparium*; CAHA, *Callicladium haldanianum*; HATR, *Haplohymenium triste*; AUAN, *Aulacomnium androgynum*; BRAR, *Bryum argenteum*; LEAL, *Leucobryum albidium*.

## Discussion

In this study, we evaluated the carbon assimilation capacity of six moss species common to the New York metropolitan region, emphasizing comparisons of photosynthetic performance between growth habits. In general, we found pleurocarpous mosses had higher A_n_ at all PPFD levels (Fig. 1). Pleurocarpous mosses tended to have higher A_max_ R_D_ and QE than acrocarpous mosses (Fig. 2). Based on a one-way t-test comparing the two groups, QE varied significantly between the two groups suggesting pleurocarpous mosses have a more sensitive, rapid photosynthetic response to non-saturating irradiance in light-limited conditions compared to acrocarpous mosses (Fig. 2). Despite the significant difference in QE, A_max_ and R_D_ were statistically insignificant between acrocarps and pleurocarps. However, Hedges’ g suggested that, with small sample sizes, a non-significant difference could still be substantial and consequential.

Thus, our results suggest a potential relationship between growth habit and photosynthetic function, with evidence that pleurocarpous species may have higher assimilation, respiration, and quantum efficiency.

The results support our hypothesis that shoot SAV_shoot_ is positively correlated with increased carbon assimilation (Fig. 3). However, SAV_shoot_ did not differ significantly by growth habit. For both groups, carbon uptake increased with SAV_shoot_, with a better fit (higher R^2^ values) when species were separated by growth habit (Fig. 3). Thus, additional factors likely underlie the observed differences in maximum assimilation rate between acrocarpous and pleurocarpous species. To fully understand this relationship, future work should evaluate the SAV of each unique species of both growth types at the tuft level (SAV_tuft_) in relation to photosynthetic capacity. Future studies should also expand the range of species sampled overall and within each group. In our study, we initially selected and collected gas exchange data from 12 species, but found that six had negative net carbon assimilation rates, making them unsuitable for LRC modeling. This could have resulted from degradation of plant material after collection or inclusion of root mass in the gas exchange measurements.

Future studies from an urban green infrastructure perspective should compare the water-retention and thermal-regulation capacities of these six species to develop a model that identifies the optimal species for green walls based on mosses’ major ecological functions in urban environments. In urban areas, depending on directionality and congestion, PPFD can range from 100 μmol m^-2^ s^-1^ to 1800 μmol m^-2^ s^-1^ (Zhang et al., 2025). Thus, decisions about green wall implementation should consider light levels when selecting species, though pleurocarpous species tend to perform best across all levels (Fig. 1). Since our results showed the pleurocarpous species have higher CO_2_ assimilation and higher quantum efficiency, we expect that they would be more effective in areas of variable light intensities. As a first step in a broader effort to advocate for moss walls as urban green infrastructure, this study suggests that pleurocarpous mosses may be the more appropriate choice.

Taken together, our results suggest that as the SAV_shoot_ of mosses increases, so does their photosynthetic capacity. Our results indicate that pleurocarpous species have higher A_max_, R_D_, and QE. This corroborates previous findings showing that pleurocarp species are more branched and less dense, which suggested an evolutionary advantage. Our results indicate that this evolutionary advantage may be for photosynthetic activity. There was no obvious difference in SAV_shoot_ between acrocarps and pleurocarps, despite observed differences in A_max_ relative to SAV_shoot_ isolated by growth type, suggesting that further investigation into the driving force is required.

## Author contributions

TM conceived the original research plan and, jointly with AB, designed the methods; acquired, analyzed, and interpreted the data; and drafted and revised the manuscript.

## Acknowledgments

We thank Dr. Luis Cardoso for his assistance with collecting microCT data and for his recommendations on analysis. We also thank Dr. Lawren Sack and Dr. Mashuri Waite for their input and recommendations on our study design. Additionally, we thank Grace Angert and Grace Beers for their lab and field assistance. Finally, we thank those who provided technical support throughout. This work was partially funded by the Columbia University E3B MA Student Research Grant.

## Data availability

All data are available in the manuscript or upon request.

