## Supplemental Table and Figures for "Linking Moss Growth Habit to Carbon Assimilation Capacity"

**Supplementary Table 1.** Photosynthetic traits derived from each species’ LRC.

| Growth Habit | Species | $A_{max}$ (nmol $CO_2$ $g^{-1}$ $s^{-1}$) | Rd (nmol $CO_2$ $g^{-1}$ $s^{-1}$) | QE | $I_{sat}$ (μmol photons $m^{-2}$ $s^{-1}$) | $I_{comp}$ (μmol photons $m^{-2}$ $s^{-1}$) |
|---|---|---|---|---|---|---|
| Acrocarpous | BRAR | 2.77 | -3.32 | 0.025 | 1080 | 160 |
| | LEAL | 1.13 | -2.57 | 0.038 | 918 | 106 |
| | SYRU | 3.05 | -0.47 | 0.01 | 883 | 50 |
| Pleurocarpous | CAHA | 4.64 | -4.99 | 0.043 | 720 | 142 |
| | HATR | 3.47 | -5.34 | 0.066 | 1468 | 203 |
| | LERI | 7.21 | -3.72 | 0.072 | 1160 | 69 |

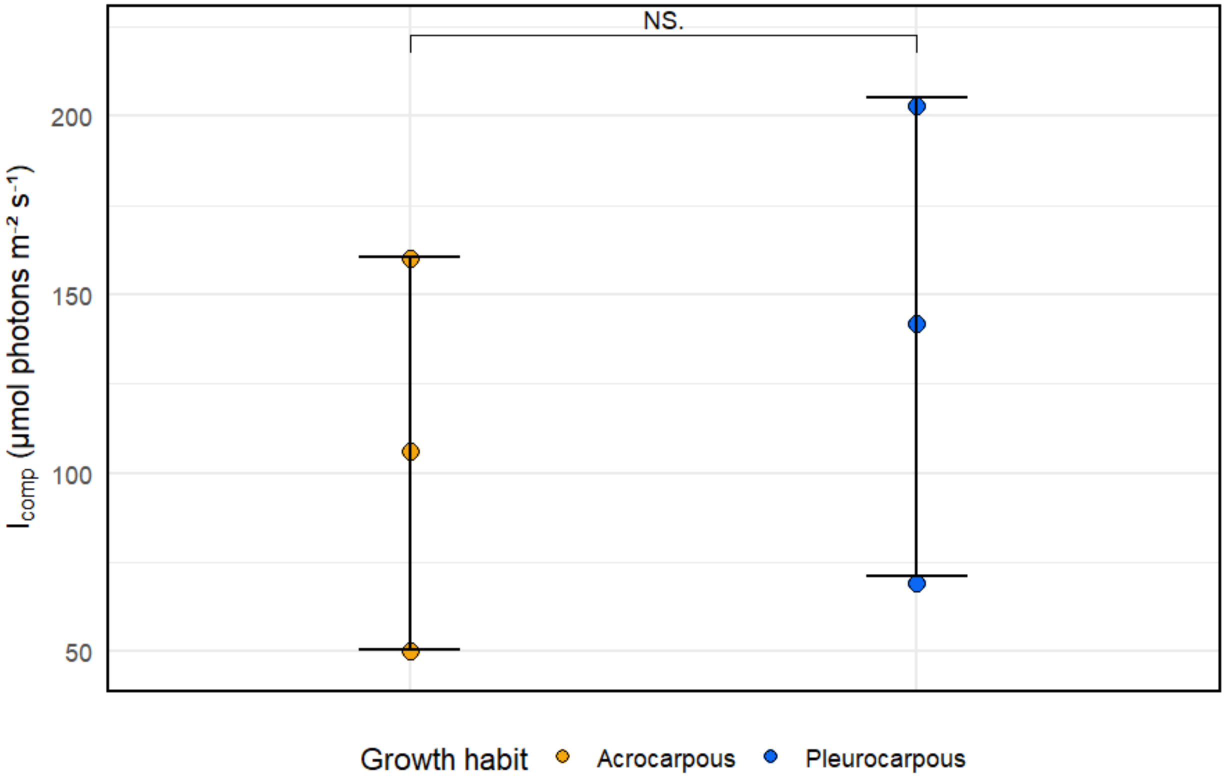


**Supplementary Figure 1.** Comparison of $I_{comp}$ by growth habit. Error bars represent one standard deviation from the mean of each growth type for each trait (NS. = not significant).

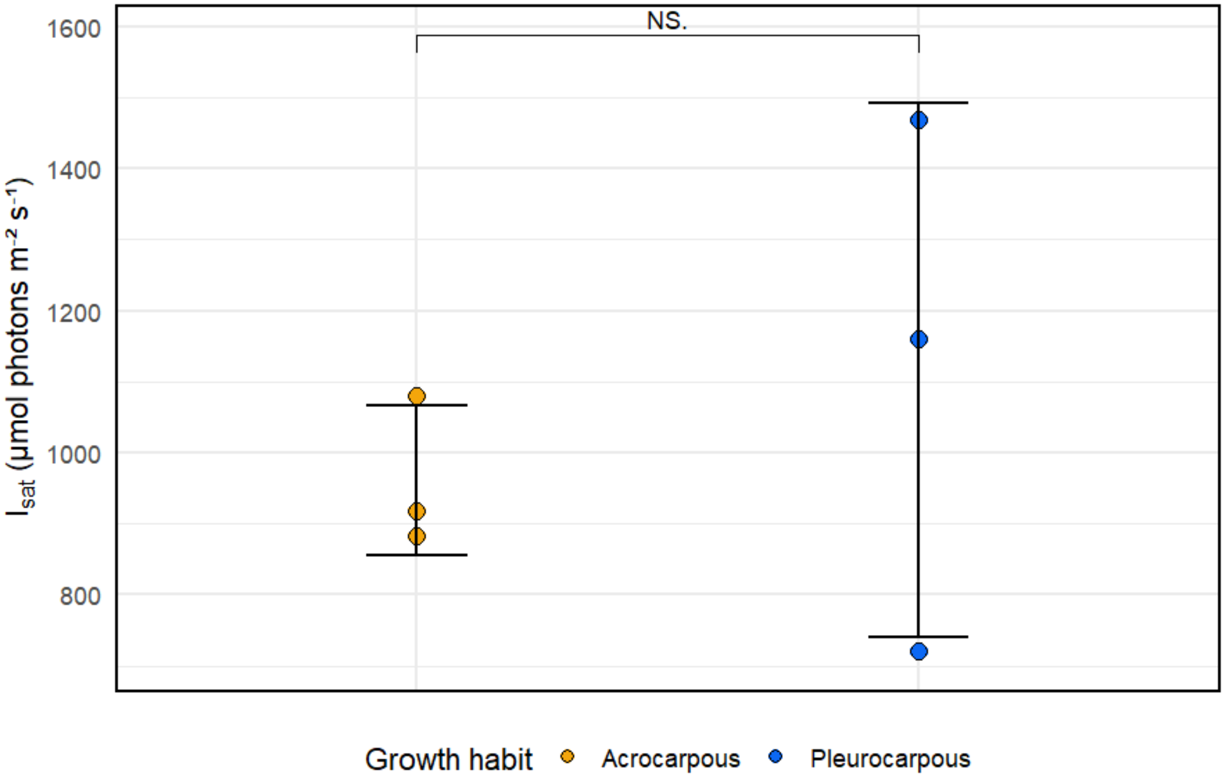


**Supplementary Figure 2.** Comparison of $I_{sat}$ by growth habit. Error bars represent one standard deviation from the mean of each growth type for each trait (NS. = not significant).
